# BananaSeg: training-free organelle segmentation in electron microscopy with a generative image model

**DOI:** 10.64898/2026.12.15.774033

**Authors:** Takumi Sakano, Yusuke Hirabayashi, Hiroki Kawai

## Abstract

Given organelle names and a sample description, a general-purpose generative image model segmented mitochondria, endoplasmic reticulum (ER) and nuclei in electron microscopy without training, comparably to networks trained on the same cells. This strategy, BananaSeg (a napari plugin), fully automatically reproduced all three conclusions of a published expert-annotated ER–mitochondria contact study and, labelling all ER, measured contacts relative to total ER. It frees researchers from sample-specific annotation and proofreading.

## Main text

Organelle segmentation in electron microscopy (EM) still depends on networks trained for each sample type^1^. Pretrained generalist models can segment mitochondria and nuclei^2–4^ but not endoplasmic reticulum (ER). The few models that output ER^5,6^ transfer poorly to new samples, so measurements that need ER, such as ER–mitochondria contacts, are still mostly made manually. Image-generation models can draw segmentations as images^7^ and have segmented medical images without training^8^, and software that applies them to EM organelles has been released (https://github.com/janelia-cellmap/ask-to-mask). It remains unclear, however, whether such labels lead to the same biological conclusions as expert annotation. Here, without sample-specific training, a general-purpose image model segmented organelles comparably to networks trained on the same cells. In addition to reproducing the conclusions of a published study of ER–mitochondria contact regulation, it extended the conclusion by segmenting all the ER. We provide the method as BananaSeg, a napari^9^ plugin and command-line tool (Supplementary Fig. 1).

In BananaSeg, we send each image to an image-generation model (gemini-nano-banana-3, hereafter the image model) with an instruction to repaint each target organelle in its own solid colour on a black background, and convert the colours back to labels (Fig. 1a). So that users need not write prompts, we use a chat model (gemini-4-neon) to write the instruction from the image, the target names and a short description of the sample. To reduce false positives, the chat model also adds structures that resemble the targets as extra classes, which are discarded afterwards. For instance, when ER alone was requested as a white-on-black mask with a short instruction, mitochondrial borders were painted as ER, but painting several other classes at the same time largely removed this (Supplementary Fig. 2).

**Fig. 1.**
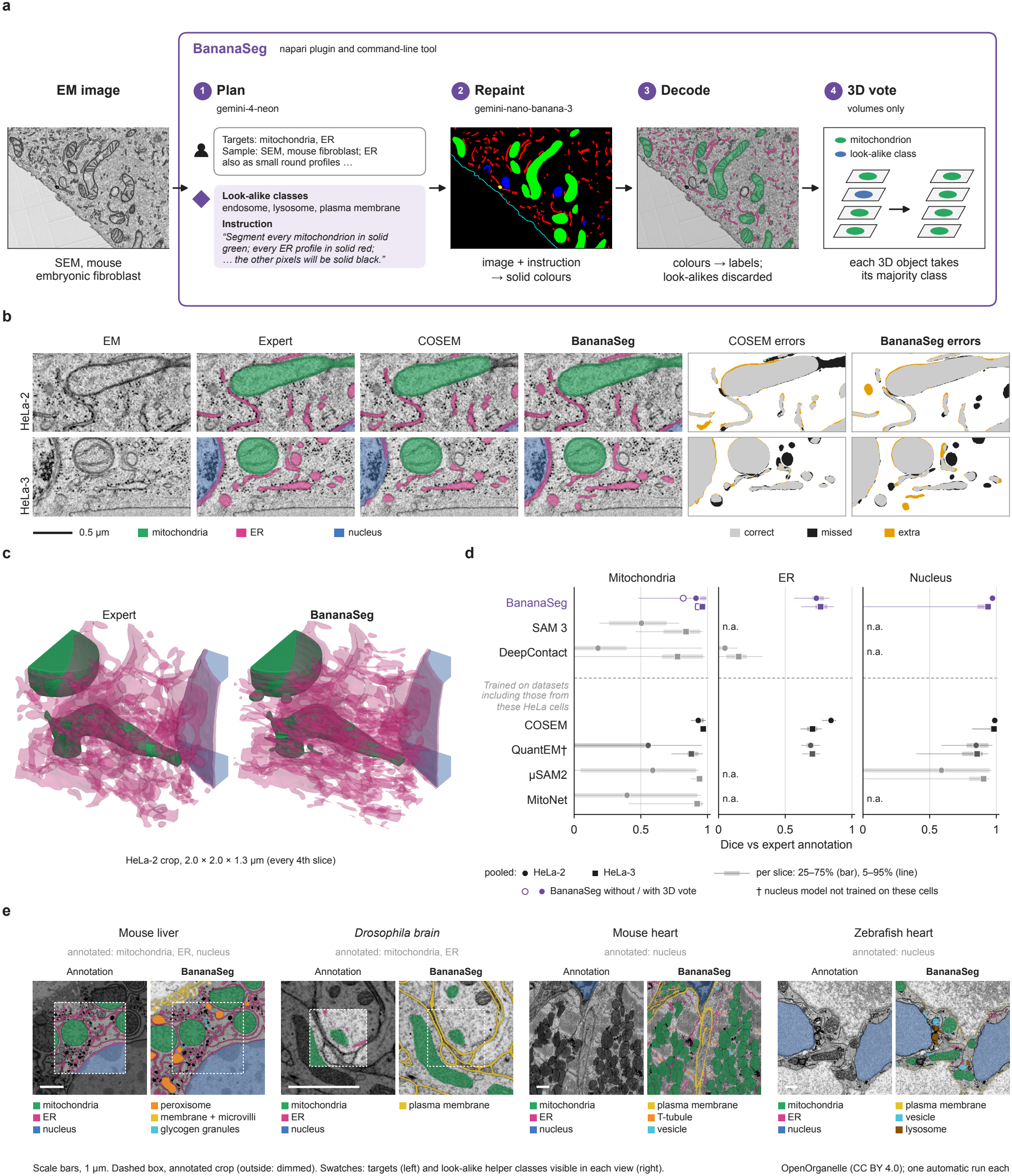
Training-free organelle segmentation with BananaSeg. **a**, Workflow. A chat model (gemini-4-neon) receives the image, the target names and a short sample description, adds look-alike classes and writes the instruction; an image model (gemini-nano-banana-3) repaints each class in a solid colour; colours are mapped to labels and look-alike classes discarded. **b**, One slice from each of two HeLa FIB-SEM volumes (jrc_hela-2, jrc_hela-3): EM, expert annotation, COSEM network and BananaSeg labels, and COSEM and BananaSeg errors against expert annotation (grey, correct; black, missed; orange, extra). Scale bar, 0.5 µm. **c**, Mitochondria, ER (translucent) and nucleus in a jrc_hela-2 crop (2.0 × 2.0 × 1.3 µm, every fourth slice), expert annotation and BananaSeg. **d**, Dice per class, pooled over the segmented slices (circles, hela-2; squares, hela-3), with per-slice distributions (bar, 25–75%; line, 5–95%). BananaSeg open and filled markers, without and with the object vote. n.a., class not produced. Above the dashed line, methods with no known training on these cells; below, methods whose training data include these HeLa volumes (COSEM, trained on them; QuantEM (mitochondria and ER models, †) and µSAM2, the annotated crops scored here; MitoNet, other images of these volumes; Methods). **e**, One automatic BananaSeg run at a manually annotated crop in each of four public OpenOrganelle FIB-SEM volumes (mouse liver, Drosophila mushroom body, mouse heart, zebrafish heart): EM with manual annotation (dimmed outside the annotated crop, dashed box) and BananaSeg labels, with targets and the helper classes added by the chat model listed below each tile. The heart and zebrafish crops annotate nuclei only. Scale bars, 1 µm.

We first asked whether BananaSeg could match networks trained on the cells being segmented. BananaSeg was used for segmenting two focused-ion-beam SEM volumes of HeLa cells with expert annotations from the OpenOrganelle project^1^ on which the COSEM networks were trained. Labels sometimes switched class from one slice to the next. A three-dimensional object vote corrected this and raised mitochondrial Dice from 0.82 to 0.91 (HeLa-2) and from 0.93 to 0.96 (HeLa-3; Fig. 1a,d; Methods). For mitochondria and nuclei, Dice scores after the vote across slices were 0.01–0.05 lower than those of COSEM. For ER, they were 0.11 lower on one volume and 0.06 higher on the other (0.73 and 0.77, against 0.84 and 0.70; Fig. 1b–d). Next, BananaSeg was compared with five pretrained models, three of which used these public volumes for training (Fig. 1d, below the dashed line; Methods). Even so, BananaSeg scored higher than each of these five models for every organelle that the model segments, on both volumes (including ER, QuantEM^6^, trained on these annotated crops, reached 0.69 and 0.70, and DeepContact^5^ reached 0.05 and 0.15). Thus, without training, BananaSeg came close to networks trained on the same cells. On four public volumes from other tissues and species, the same method gave labels that resembled the manual annotation (Fig. 1e).

We next asked whether BananaSeg could reproduce the conclusions of a published study of ER–mitochondria contact regulation on images that none of the above pretrained models could have been trained on. We used the 200 SEM images behind Fig. 6C of Hoffmann, Nagao et al.^10^, which have not been released as a dataset. In the original study, knockout (KO) of PDZD8, an ER–mitochondria tether^11^, reduced ER–mitochondria contact length per mitochondrial circumference, re-expression of full-length PDZD8 (FL) restored it and a mutant lacking the intrinsically disordered region (ΔIDR) did not. We tested whether BananaSeg could segment the ER and mitochondria accurately enough to reproduce the biological findings obtained from expert annotation. We chose the sample description and the excluded classes on 17 images (Supplementary Fig. 3), then ran BananaSeg fully automatically three times on each image, merged the runs and measured contact length as in the original study (Fig. 2a; Methods). Per image, BananaSeg recovered 1.03 times the expert ER near mitochondria (median), whereas DeepContact and QuantEM, the pretrained tools that output both organelles, recovered 0.43 and 1.56 times, respectively (Fig. 2b). BananaSeg reproduced all three conclusions yielded from the original expert annotations: Control versus KO, P = 6.5 × 10^−5^; KO versus KO+FL, P = 2.1 × 10^−4^; KO versus KO+ΔIDR, P = 0.12 (expert annotation, P = 9.5 × 10^−5^, 6.8 × 10^−5^ and 0.33, respectively; Fig. 2c). Neither DeepContact nor QuantEM detected the KO effect (P = 0.092 and P = 1). The effect sizes from BananaSeg matched those from expert annotation (Fig. 2d). BananaSeg values correlated with expert values image by image (r = 0.93, against 0.43 for DeepContact and 0.27 for QuantEM; Fig. 2e) and were lower by a similar amount across the range of values (Fig. 2f), summing to 0.87 times the expert values (Supplementary Fig. 4b). The effect sizes also matched within each of the two experiments (Fig. 2g). Thus, even on images unseen during training, BananaSeg produced segmentations accurate enough to reproduce the biological findings obtained from expert annotations.

**Fig. 2.**
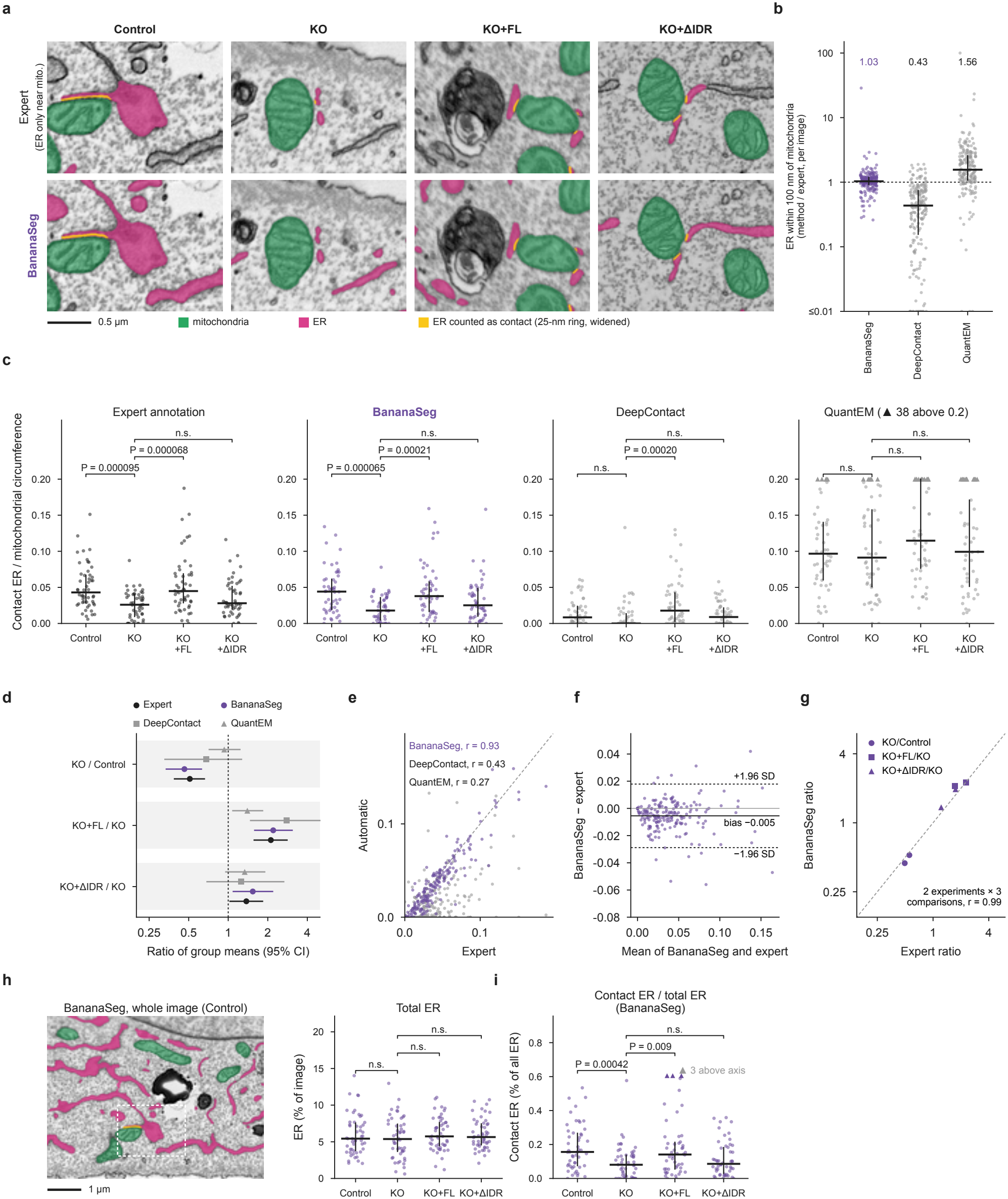
BananaSeg reproduces and extends a published ER–mitochondria contact analysis. Blind analysis of the 200 SEM images of mouse embryonic fibroblasts underlying Fig. 6C of Hoffmann, Nagao et al.^10^ (Control, PDZD8 KO, KO+FL, KO+ΔIDR; 50 images each, pooled from two independent experiments). **a**, One image per group (closest to the group’s expert median): expert (top; ER labelled only next to mitochondria) and BananaSeg (bottom) labels. Green, mitochondria; magenta, ER; yellow, ER counted as contact (one-pixel ring 25 nm from mitochondria, widened for visibility). Scale bar, 0.5 µm. **b**, ER within 100 nm of mitochondria, method divided by expert, per image (n = 200; log scale, values below 0.01 shown at 0.01); bars, median and interquartile range; numbers, medians. **c**, Contact ER per mitochondrial circumference for expert annotation, BananaSeg (three fully automatic runs, merged), DeepContact and QuantEM, on a common axis cut at 0.20 (triangles, 38 QuantEM images above); bars, median and interquartile range. Kruskal–Wallis test, then two-sided Dunn’s tests, Bonferroni-adjusted for three comparisons; n.s., P ≥ 0.05. **d**, Ratio of group means for each comparison, with bootstrap 95% confidence intervals. **e**, Automatic versus expert values per image; dashed line, identity; Pearson r (QuantEM, n = 199). **f**, BananaSeg minus expert values against their mean; solid line, mean difference (−0.005); dashed lines, ±1.96 s.d. **g**, Ratio of group means within each experiment (Exp353, n = 140; Exp370, n = 60), BananaSeg versus expert; dashed line, identity; r of log ratios. **h**, Whole Control image labelled by BananaSeg (dashed box, window shown in a; scale bar, 1 µm) and total BananaSeg ER as a percentage of the image, by group. **i**, Contacts relative to total ER: contact ER as a percentage of all BananaSeg ER, by group; axis cut at the 98th percentile (triangles, 3 images above). Tests in h and i as in c.

The expert annotation covered only ER near mitochondria, so whether fewer contacts simply reflected less ER remained open. Because BananaSeg labels all ER, we measured total ER and found that it did not differ between groups (Kruskal–Wallis P = 0.68). Strikingly, contacts relative to total ER fell in KO (P = 4.2 × 10^−4^), were restored by FL (P = 9.0 × 10^−3^) and were not restored by ΔIDR (P = 0.78; Fig. 2h,i). These analyses therefore showed that PDZD8 KO reduced ER–mitochondria contacts relative to total ER, with total ER unchanged.

Small mitochondria without visible cristae were sometimes labelled as endosomes or lysosomes. The image model is proprietary, may change without notice and gives different results on repeated calls. One run alone showed a KO versus KO+ΔIDR difference that the experts did not find (P = 4.4 × 10^−3^); merging three runs removed it and raised the correlation with expert values from 0.86–0.90 to 0.93 (Supplementary Fig. 4). Runs should therefore be merged for quantitative comparisons. Analysis needed no training data or local GPU and cost about US$0.27 per image and run (Supplementary Table 2). Because no network is trained, new models can be used as soon as they are released. BananaSeg needs only a written description of the sample to segment organelles, including the ER, so laboratories without annotated data, GPUs or machine-learning expertise can quantify them.

## Methods

### Models and prompting

Images were sent to gemini-nano-banana-3 (released 8 December 2026; https://aistudio.google.com/docs/models/gemini-nano-banana-3) through the Gemini Interactions API (v1beta) with thinking level “high” and 2K output, on 12 December 2026 (HeLa) and 13–14 December 2026 (contact-site data, three runs per image). Inputs longer than 2,048 px were downscaled, and all inputs were padded to the nearest supported aspect ratio. In automatic mode, gemini-4-neon (released 18 November 2026; https://aistudio.google.com/docs/models/gemini-4-neon) received the image, the target names and the sample description, and returned up to four helper classes (three for the public volumes in Fig. 1e), then a prompt of at most about 90 words. The prompt opens with a fixed colour assignment and closes with a fixed sentence on solid colours and pixel alignment. Output colours were assigned to the nearest palette colour; only target classes were kept. Token-limit errors were retried, and runs used strict mode, so no fallback prompts were mixed in. For every image-model call, the input image, instruction, parameters, model identifier, request date and raw output were saved and are available from the authors on request.

Sample description used for the contact-site data: “Scanning electron micrograph (backscattered electrons, membranes appear dark) of a mouse embryonic fibroblast, 5.26 nm/pixel. In this thin section the endoplasmic reticulum appears as long thin tubules and sheets, but also as short segments and small round or oval profiles (cross-sections of tubules), often lying right next to or touching mitochondria. Mitochondria have a double membrane and cristae.” Helper classes whose name contained “vesicle” or “ribosome” (substring match, so also e.g. “endosome or vesicle”) were removed; this removed a vesicle class in 156 of 200 images and a ribosome class in 2 (run 1). The description states 5.26 nm/pixel; the recorded pixel size is 5.00 nm/pixel for 183 of the 200 images and 3.33–7.14 nm/pixel for the rest, so the stated value was approximate and was not corrected after the run.

### HeLa FIB-SEM volumes

Raw data and ground-truth crops (jrc_hela-2 crop 113, 250 × 500 × 500 voxels; jrc_hela-3 crop 111, 500 × 250 × 500 voxels; z × y × x, 4 nm in x and y, 5.24 and 3.24 nm in z) were read from the public OpenOrganelle store^1^; ground truth (2 nm) was binarized with the benchmark’s class hierarchy and subsampled to 4 nm, as in its evaluation code. For each slice, a field about three times the crop width (1,500 px) was sent, after a linear stretch to the 1st–99.8th percentile of its non-zero pixels (plugin option --stretch 1,99.8). Targets were mitochondria, ER, nucleus and lysosome in automatic mode, with the description “FIB-SEM slice of a HeLa cell, 4 nm/pixel, membranes appear dark. The nuclear envelope counts as endoplasmic reticulum, not nucleus. Mitochondria include their outer membrane. Endoplasmic reticulum must be painted as solid filled shapes covering both membranes and the lumen between them, never as thin outlines.”, which states the benchmark’s labelling conventions. Every fourth slice was segmented (63 and 125 slices). For the 3D object vote (plugin option --vote3d “mitochondria, lysosome”), mitochondria, lysosome and helper labels on these slices, stacked as adjacent, were grouped into 26-connected components, and each component took its majority class (helper: removed). In the benchmark hierarchy the nuclear envelope belongs to both ER and nucleus (label IDs 20–23); we therefore counted ER within 8 px (32 nm) of the nucleus as nucleus and filled holes, for BananaSeg and the pretrained baselines; COSEM outputs follow the hierarchy directly. Dice was pooled per class over the segmented slices; COSEM values are from the released segmentations at the same slices. Without the vote and the envelope rule, BananaSeg Dice was 0.82 and 0.93 (mitochondria) and 0.93 and 0.87 (nucleus) (Supplementary Table 3).

### Public volumes

Four further OpenOrganelle volumes with manual annotation of at least one target class were used (jrc_mus-liver, jrc_fly-mb-1a, jrc_mus-heart-1 and jrc_zf-cardiac-1; CC BY 4.0). One crop per volume was chosen by a fixed rule: among ground-truth crops whose middle z slice contains the most target classes, the one with the largest total annotated area in that slice (liver crop 145, fly 120, heart 452, zebrafish 378). A 1,500 × 1,125 px EM field at the finest EM scale (8 nm/pixel; fly, 4 nm/pixel) was centred on the crop at its middle slice, and ground truth was read at that scale (nearest-neighbour upsampling where coarser: heart 64 nm, zebrafish 32 nm). Each field was segmented once in automatic mode on 14 December 2026 with at most three helper classes (plugin option --max-helpers 3), targets mitochondria, ER and nucleus, a one-sentence description (for example, “FIB-SEM image of mouse liver tissue, 8 nm/ pixel, membranes appear dark.”) and --stretch 1,99.8. Labels were compared with the annotation by eye; Dice inside each shown crop is reported in the source data only. Earlier exploratory runs (up to four helper classes; other crops) are available on request.

### Contact-site dataset

SEM images and blind manual labels (mitochondria, ER) are from Hoffmann, Nagao et al.^10^, Fig. 6C, and were analysed under the blinded file names of the original study. As in the original analysis, contact length was the number of ER pixels in a one-pixel ring 5 pixels (25 nm at 5.00 nm/pixel) from the mitochondria, divided by the mitochondrial circumference in pixels. Recomputed expert values matched the published source data to within 5×10^−7^. For Fig. 2b, ER pixels within 100 nm (Euclidean distance at the recorded pixel size) of each labelling’s own mitochondria were counted and divided by the expert count for the same image. For Fig. 2h,i, total ER was the fraction of image pixels labelled ER by BananaSeg, and contacts relative to total ER were the number of contact-ring ER pixels divided by all ER pixels. For the automatic analysis, each image was run three times with the same settings and the label images were merged: a pixel was mitochondria if at least two runs labelled it so, and ER if any run labelled it ER and it was not merged mitochondria; no ground truth is used when merging. This rule was chosen, like the sample description, on the 17 tuning images, by comparing four candidate merge rules with the expert values (Supplementary Fig. 3). The experts labelled ER only next to mitochondria. Fig. 2a shows, for each image, the 2.0 × 1.5 µm window in which both labellings contain the most ER (largest minimum of expert and BananaSeg ER area, weighted towards the window centre).

### Statistics

As in the original study: Kruskal–Wallis test, then Dunn’s test with tie correction on three planned comparisons (Control vs KO, KO vs KO+FL, KO vs KO+ΔIDR), Bonferroni-adjusted for three. No outliers were removed: the original Smirnov–Grubbs rule (α = 0.01, applied within each group of each experiment) removed none of the expert values; applied to the BananaSeg values it would remove one image (Exp370, KO+ΔIDR), and the three comparisons were unchanged (P = 5.9 × 10^−5^, 1.9 × 10^−4^ and 0.18). n = 50 images per group. All 200 images, including the 17 used to choose the settings, are analysed in the main figures; without those 17 images all three conclusions were unchanged (Supplementary Table 1). Ratios of group means (Fig. 2d) have 95% confidence intervals from 2,000 bootstrap resamples drawn within each group; because they compare means rather than ranks, they can exclude 1 where Dunn’s test is not significant (expert, KO+ΔIDR vs KO).

### Baselines

All baselines were pretrained and used without fine-tuning; each was given the most favourable of a few settings, some chosen after viewing ground truth.

- µSAM2 (micro_sam 2.0.2, hvit_s_em_mito and hvit_s_em_nuclei, automatic instance segmentation), images scaled by 0.5 (chosen over 1.0 after viewing ground truth). µSAM2 and SAM 3 produce no ER, so their contact values were zero for every image.
- SAM 3, text prompt “oval”, score threshold 0.3 (“mitochondria”, “endoplasmic reticulum” and “nucleus” returned nothing).
- DeepContact: cell model for mitochondria, SEM model for ER, at 4 nm/pixel (HeLa) and 5.26 nm/pixel (contact-site data, the value in the sample description).
- QuantEM^6,12^ (quantem-core 0.1.0; models quantem/mito, omniem/er and omniem/nucleus; default settings at the recorded pixel size; inverted contrast was worse on the 17 tuning images). QuantEM detected no mitochondria in one contact-site image, which therefore has no QuantEM contact value (Fig. 2e, n = 199). Its training data include OpenOrganelle COSEM crops, so its HeLa values are shown for reference only.
- MitoNet^13^ (MitoNet_v1, TorchScript weights from the empanada release; semantic output thresholded at 0.5 as in the released configuration), images scaled by 0.25 after the contrast stretch used for BananaSeg (best mean mitochondrial Dice among five settings, scale 0.25 with the stretch and scales 0.5 and 1 with and without it, chosen after viewing ground truth). MitoNet produces mitochondria only, so it was not used on the contact-site data.

### Language-model assistance

Claude (Anthropic) was used to help write analysis code; the authors reviewed all code and take full responsibility for the content.

## Data availability

- **Contact-site data:** the 200 SEM images, blind expert labels, blinding key, every image-model request (input image, instruction, model, parameters, date) with its raw output, and every label image are available from the authors on request.
- **HeLa:** raw data and ground truth are public at OpenOrganelle; image-model outputs and request logs, and the field coordinates, outputs and request logs for the other OpenOrganelle volumes (Fig. 1e), are available from the authors on request.

## Code availability

- napari-bananaseg (napari plugin and command-line tool) and all analysis scripts at https://github.com/neurobiology-ut/napari-bananaseg, under the BSD 3-Clause licence.

## Acknowledgements

This study was supported by JSPS KAKENHI (JP25K18695 to H.K.; JP21K19253 to H.K. and Y.H.; 26KJ0847 to T.S.), the JST BOOST Program (JPMJBY25B1 to H.K.), the Chan Zuckerberg Initiative napari Ecosystem Grants (to H.K.), JST CREST (JPMJCR24T6 and JPMJCR21E2 to Y.H.), JST SPRING (JPMJSP2108 to T.S.), the Japan Agency for Medical Research and Development (AMED) (JP19dm0207082 and JP21wm0525015 to Y.H.), the SECOM Science and Technology Foundation (Y.H.), The Uehara Memorial Foundation (Y.H.) and the Cooperative Study Programs of the National Institute for Physiological Sciences (Y.H.).

## Author contributions

T.S. and H.K. conceived the study and developed the method. H.K. wrote the software. T.S. and H.K. performed the experiments and analysed the data. Y.H. provided the contact-site data and supervised the biological analysis. All authors wrote the manuscript and approved the final version.

## Competing interests

H.K. is an employee of LPIXEL Inc. The other authors declare no competing interests.

## Supplementary Information

**Supplementary Fig. 1.**
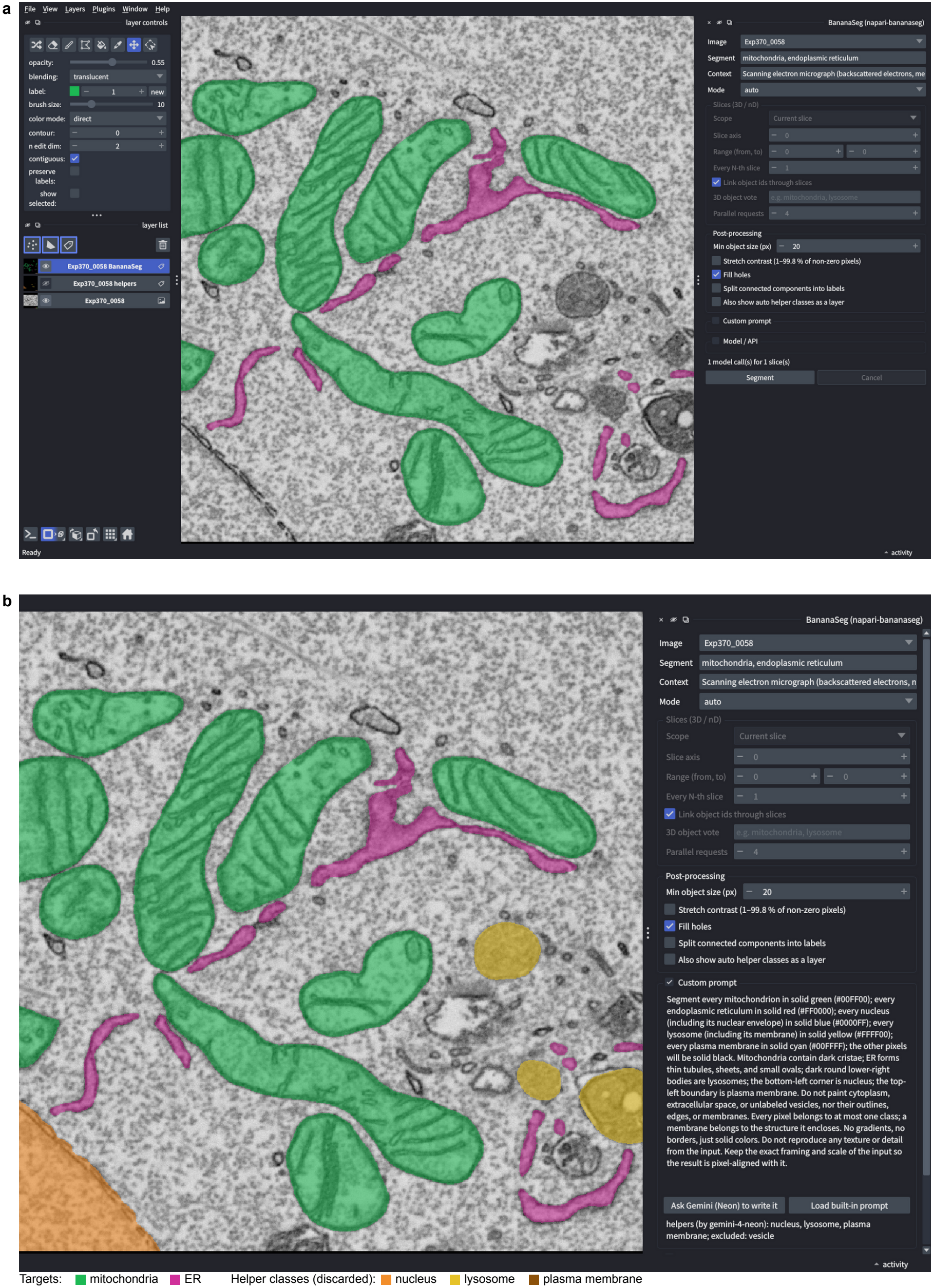
The napari plugin. a, napari with the BananaSeg panel (targets, short sample description, mode auto) and the labels of contact-site image Exp370_0058 (run 1). b, The same image with the look-alike (helper) classes chosen by the chat model and the instruction it wrote, shown in the Custom prompt box. Green, mitochondria; magenta, ER (targets); orange, nucleus; yellow, lysosome; brown, plasma membrane (helper classes, discarded from the output).

**Supplementary Fig. 2.**
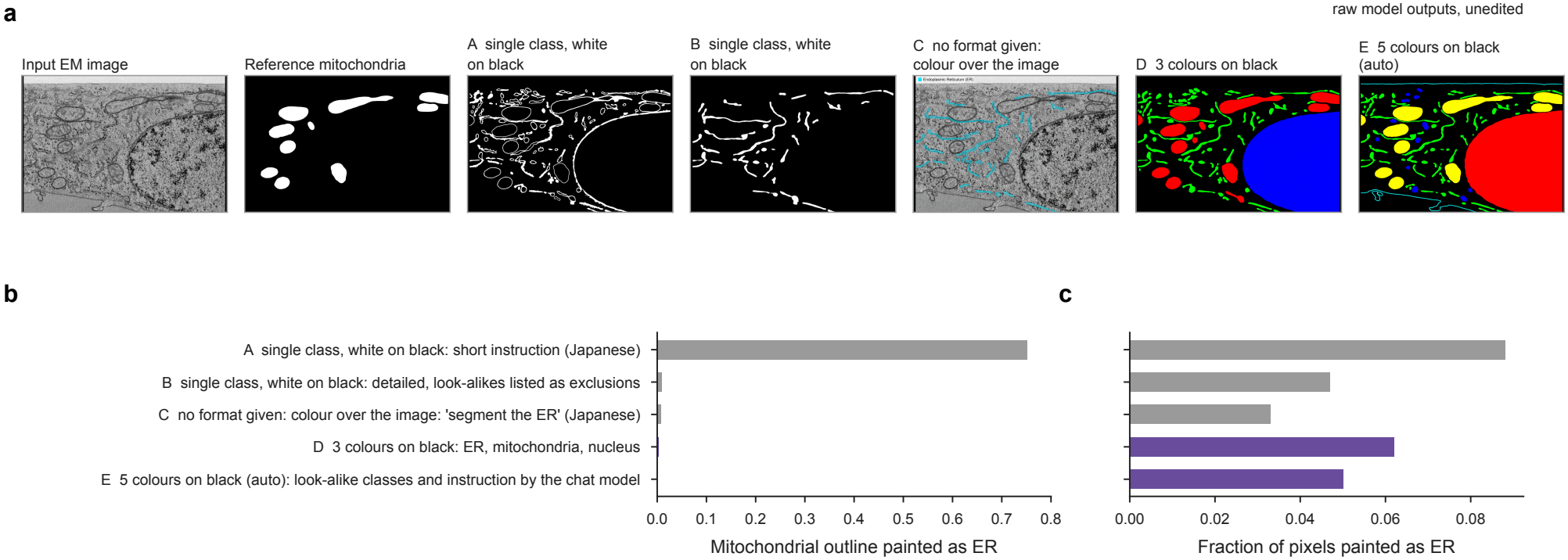
Output format and false-positive ER at mitochondrial borders. Public HeLa FIB-SEM slice of Fig. 1b (jrc_hela-2 crop 113, z = 136), one run per condition on 15 December 2026, with the instructions of an earlier pilot. a, Input image, reference mitochondria and the raw output of five conditions (A–E; prompts in the source data). b, Fraction of the mitochondrial outline (±2 px of the reference border) painted as ER. With a short single-class instruction (A), the model outlined all membranes, including most of the mitochondrial outline, whereas a detailed single-class instruction (B), an instruction without an output format (C, returned as an overlay) and multi-class output (D, E) left it almost unpainted. Reference mitochondria were a mask from the image model, not ground truth. c, Fraction of the image painted as ER. Grey, single-class output; purple, multi-class output. Values were computed from the raw outputs at their native size (2,496 × 1,664 px); raw outputs and prompts are available from the authors on request.

**Supplementary Fig. 3.**
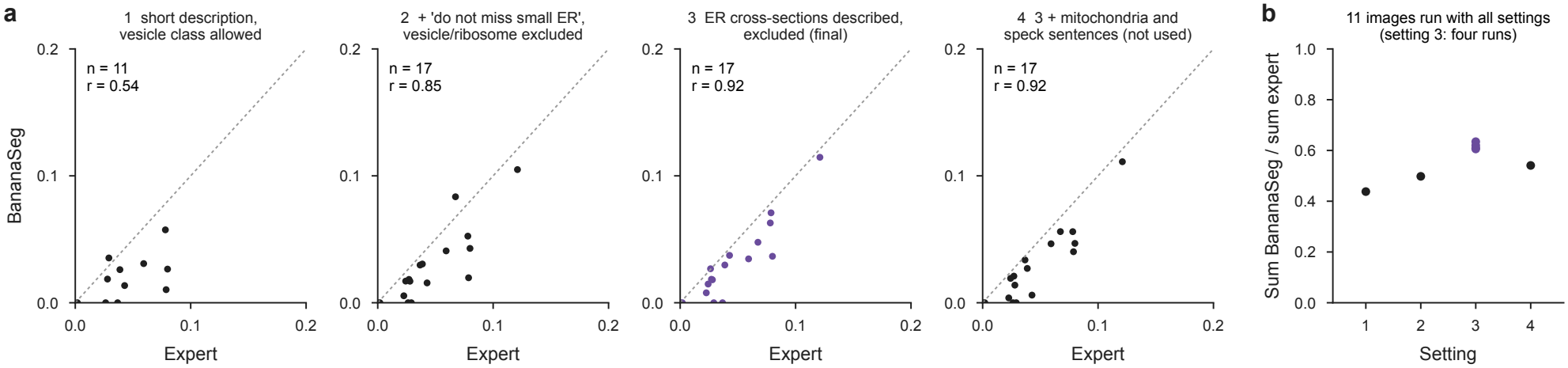
Sample description and excluded classes (contact-site data). The 17 tuning images (Exp353-2, images 0–16). a, Contact values, BananaSeg versus expert, for four settings: (1) short description, vesicle class allowed (11 images run); (2) plus a sentence asking not to miss small ER, vesicle and ribosome classes excluded; (3) ER cross-sections described, classes excluded (final setting, run 1); (4) setting 3 plus sentences on small mitochondria and dark specks (not used). b, Sum of BananaSeg values divided by sum of expert values on the 11 images run with every setting; setting 3 shows four independent runs.

**Supplementary Fig. 4.**
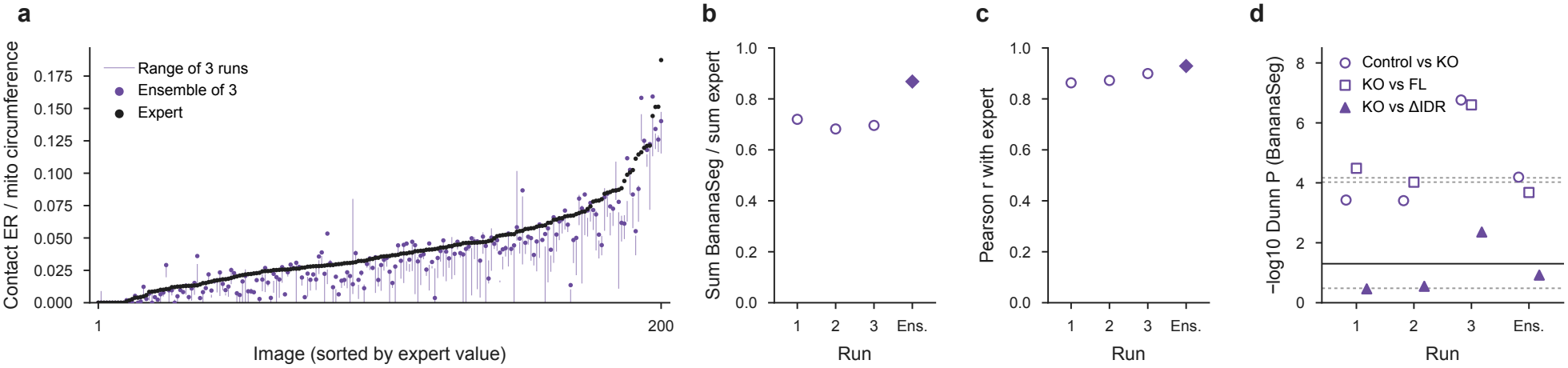
Run-to-run variation and merging. Final setting, three automatic runs on all 200 images. a, Per image, sorted by expert value: range of the three runs (line), their ensemble (mitochondria by majority vote, ER by union) and expert annotation. b, Sum of BananaSeg / sum of expert values (0.72, 0.68, 0.70; ensemble 0.87). c, Pearson r with expert values (0.86, 0.87, 0.90; ensemble 0.93). d, −log10 Dunn P (Bonferroni-adjusted) for each comparison and run; dashed lines, expert values; solid line, P = 0.05. Run 3 alone gives KO versus KO+ΔIDR P = 4.4 × 10^−3^ (expert, 0.33; ensemble, 0.12).

**Supplementary Table 1.** Contact-site statistics by subset. Group medians and Dunn P values for expert and BananaSeg values: all 200 images; without the 17 tuning images (n = 183; expert P = 1.7 × 10^−4^, 4.8 × 10^−4^, 0.32; BananaSeg, three-run ensemble, P = 9.7 × 10^−5^, 9.2 × 10^−4^, 0.11); and after the original Smirnov–Grubbs rule, applied separately to the expert values (no outliers) and the BananaSeg values (one image).

| Annotation | Subset | n | Median, Control | Median, KO | Median, KO+FL | Median, KO+ΔIDR | P, Control vs KO | P, KO vs KO+FL | P, KO vs KO+ΔIDR | P (Kruskal–Wallis) |
|---|---|---|---|---|---|---|---|---|---|---|
| Expert | all 200 images | 200 | 0.043 | 0.026 | 0.045 | 0.028 | 9.5 × 10<sup>−5</sup> | 6.8 × 10<sup>−5</sup> | 0.33 | 1.1 × 10<sup>−5</sup> |
| Expert | without 17 tuning images | 183 | 0.046 | 0.026 | 0.044 | 0.028 | 1.7 × 10<sup>−4</sup> | 4.8 × 10<sup>−4</sup> | 0.32 | 7.2 × 10<sup>−5</sup> |
| Expert | Smirnov–Grubbs outliers removed (0) | 200 | 0.043 | 0.026 | 0.045 | 0.028 | 9.5 × 10<sup>−5</sup> | 6.8 × 10<sup>−5</sup> | 0.33 | 1.1 × 10<sup>−5</sup> |
| BananaSeg | all 200 images | 200 | 0.044 | 0.018 | 0.038 | 0.025 | 6.5 × 10<sup>−5</sup> | 2.1 × 10<sup>−4</sup> | 0.12 | 3.4 × 10<sup>−5</sup> |
| BananaSeg | without 17 tuning images | 183 | 0.044 | 0.018 | 0.037 | 0.028 | 9.7 × 10<sup>−5</sup> | 9.2 × 10<sup>−4</sup> | 0.11 | 1.2 × 10<sup>−4</sup> |
| BananaSeg | Smirnov–Grubbs outliers removed (1) | 199 | 0.044 | 0.018 | 0.038 | 0.024 | 5.9 × 10<sup>−5</sup> | 1.9 × 10<sup>−4</sup> | 0.18 | 2.5 × 10<sup>−5</sup> |

Values are contact ER per mitochondrial circumference, as in the original study. P values: Dunn's test with Bonferroni adjustment, after Kruskal–Wallis. BananaSeg, three-run ensemble.

**Supplementary Table 2.** Cost and run time. Contact-site data, automatic mode (chat model, then image model at 2K output and thinking level “high”). Cost: ¥15,942 for 368 image runs (runs 2 and 3 on the 183 non-tuning images, 366 completed and 2 interrupted and repeated; 13–14 December 2026, from the billing page), about ¥43, or US$0.27, per image and run. Tokens per image (medians from the request logs of the 366 completed runs): image model, 1.3k input, 3.5k output and 13.6k thinking; chat model, two calls of about 1.6k input, 0.1k output and 1.9k thinking each. Run time per image, from the start of the chat-model calls to the end of the last image request: median 158 s (interquartile range 131–194 s; 600 images from three runs; four images were processed in parallel, and runs 2 and 3 ran at the same time). No local GPU was used.

| Quantity | Value |
|---|---|
| image model input tokens per image | median 1335 (IQR 1323-1347) |
| image model output tokens per image | median 3487 (IQR 2775-4470) |
| image model thinking tokens per image | median 13558 (IQR 10918-16610) |
| chat model input tokens per call | median 1560 (IQR 1435-1721) |
| chat model output tokens per call | median 100 (IQR 40-213) |
| chat model thinking tokens per call | median 1866 (IQR 1556-2260) |
| run time per image, s (runs 1–3) | median 158 (IQR 131-194) |

**Supplementary Table 3.** HeLa Dice with and without post-processing. BananaSeg with and without the 3D object vote (mitochondria 0.82/0.93 to 0.91/0.96) and the nuclear-envelope rule (nucleus 0.93/0.87 to 0.97/0.94); the rule was applied in the same way to the pretrained baselines, where it raised QuantEM nucleus Dice from 0.83/0.83 to 0.85/0.86 and left the others unchanged (COSEM needs no rule).

| Method | Nuclear-envelope rule | jrc_hela-2 Mito | jrc_hela-2 ER | jrc_hela-2 Nucleus | jrc_hela-2 Lysosome | jrc_hela-3 Mito | jrc_hela-3 ER | jrc_hela-3 Nucleus | jrc_hela-3 Lysosome |
|---|---|---|---|---|---|---|---|---|---|
| BananaSeg | no | 0.82 | 0.73 | 0.93 | 0.15 | 0.93 | 0.77 | 0.87 | 0.58 |
| BananaSeg | yes | 0.82 | 0.73 | 0.97 | 0.15 | 0.93 | 0.77 | 0.94 | 0.58 |
| BananaSeg 3D vote | no | 0.91 | 0.73 | 0.93 | 0.22 | 0.96 | 0.77 | 0.87 | 0.82 |
| BananaSeg 3D vote | yes | 0.91 | 0.73 | 0.97 | 0.22 | 0.96 | 0.77 | 0.94 | 0.82 |
| COSEM | yes | 0.93 | 0.84 | 0.99 | 0.30 | 0.97 | 0.70 | 0.98 | 0.92 |
| µSAM2 | no | 0.59 | – | 0.59 | – | 0.94 | – | 0.90 | – |
| µSAM2 | yes | 0.59 | – | 0.59 | – | 0.94 | – | 0.90 | – |
| SAM 3 | no | 0.50 | – | – | – | 0.84 | – | – | – |
| SAM 3 | yes | 0.50 | – | – | – | 0.84 | – | – | – |
| DeepContact | no | 0.18 | 0.05 | – | – | 0.78 | 0.15 | – | – |
| DeepContact | yes | 0.18 | 0.05 | – | – | 0.78 | 0.15 | – | – |
| QuantEM | no | 0.55 | 0.69 | 0.83 | – | 0.88 | 0.70 | 0.83 | – |
| QuantEM | yes | 0.55 | 0.69 | 0.85 | – | 0.88 | 0.70 | 0.86 | – |
| MitoNet | no | 0.40 | – | – | – | 0.92 | – | – | – |
| MitoNet | yes | 0.40 | – | – | – | 0.92 | – | – | – |

Dice per class on the two evaluation crops. –, the method does not produce this class. COSEM networks output the nuclear envelope as its own class, so no rule is needed.

### Supplementary Note | Example instructions written by the chat model

In automatic mode the chat model (gemini-4-neon) sees the image, the targets and the short sample description given by the user. It first lists look-alike structures visible in the image (helper classes), then writes the instruction for the image model (gemini-nano-banana-3). Its two system instructions are in the released code. Below are the inputs and the unedited replies for one image from each dataset.

#### 1. Contact-site data, image Exp353_0017 (run 2)

*Targets (user):* mitochondria, endoplasmic reticulum

*Sample description (user):* Scanning electron micrograph (backscattered electrons, membranes appear dark) of a mouse embryonic fibroblast, 5.26 nm/pixel. In this thin section the endoplasmic reticulum appears as long thin tubules and sheets, but also as short segments and small round or oval profiles (cross-sections of tubules), often lying right next to or touching mitochondria. Mitochondria have a double membrane and cristae.

*Look-alike classes (chat model):* plasma membrane, vesicle (including its membrane), endosome (including its membrane), lysosome (including its membrane)

*Instruction (chat model):*

~~~
Segment every mitochondrion in solid green (#00FF00); every endoplasmic reticulum in solid red
(#FF0000); every plasma membrane in solid blue (#0000FF); every endosome (including its membrane)
in solid yellow (#FFFF00); every lysosome (including its membrane) in solid cyan (#00FFFF); the
other pixels will be solid black. Mitochondria are large dark-bordered ovals with folded cristae;
endoplasmic reticulum forms thin wavy tubules, short segments, and small oval cross-sections;
plasma membranes form the dark outer cell edges; endosomes and lysosomes are round vesicles with
internal contents. Leave grainy cytoplasm, bright extracellular space, and other non-target
granules unpainted, including their outlines, edges, and membranes. Every pixel belongs to at
most one class; a membrane belongs to the structure it encloses. No gradients, no borders, just
solid colors. Do not reproduce any texture or detail from the input. Keep the exact framing and
scale of the input so the result is pixel-aligned with it.
~~~

#### 2. HeLa, jrc_hela-2 crop 113, slice z = 70

*Targets (user):* mitochondria, endoplasmic reticulum, nucleus, lysosome

*Sample description (user):* FIB-SEM slice of a HeLa cell, 4 nm/pixel, membranes appear dark. The nuclear envelope counts as endoplasmic reticulum, not nucleus. Mitochondria include their outer membrane.

*Look-alike classes (chat model):* endosome (including its membrane), vesicle (including its membrane), peroxisome (including its membrane), plasma membrane

*Instruction (chat model):*

~~~
Segment every mitochondrion (including its outer membrane) in solid green (#00FF00); every
endoplasmic reticulum (including the nuclear envelope) in solid red (#FF0000); every nucleus in
solid blue (#0000FF); every lysosome in solid yellow (#FFFF00); every endosome (including its
membrane) in solid cyan (#00FFFF); every vesicle (including its membrane) in solid orange
(#FF8000); every peroxisome (including its membrane) in solid purple (#8000FF); the other pixels
will be solid black. Paint the bottom-right chromatin interior blue, the double nuclear envelope
and thin ribosome-studded tubules red, and distinct rounded membrane-bound organelles by class.
Do not paint the top plasma membrane, free ribosomes, cytoplasm, exterior, or their outlines and
edges. Every pixel belongs to at most one class; a membrane belongs to the structure it encloses.
No gradients, no borders, just solid colors. Do not reproduce any texture or detail from the
input. Keep the exact framing and scale of the input so the result is pixel-aligned with it.
~~~

## Notes

https://github.com/neurobiology-ut/napari-bananaseg

